# Metabolic architecture in treatment-resistant depression and brain stimulation effects converge on medial prefrontal-basal ganglia circuits

**DOI:** 10.64898/2026.12.14.773473

**Authors:** Ying-Zhe Lee, Chun-Wei Hsu, Yi-Ting Lin, Yuh-Feng Wang, Li-Hung Chang, Cheng-Ta Li, Ching-Po Lin

## Abstract

Current understanding of the neural circuitry of treatment-resistant depression (TRD) derives largely from resting-state functional MRI (fMRI), which may not fully capture the brain’s metabolic architecture. How this architecture is altered in TRD, and whether brain stimulation can modify it, remains unclear. Here we combined [^18^F]fluorodeoxyglucose positron emission tomography (FDG-PET) and fMRI to characterize cerebral metabolism across regional, inter-regional and network scales, and investigated how this architecture responds to sham-controlled left DLPFC 10-Hz repetitive transcranial magnetic stimulation (rTMS), intermittent theta-burst stimulation (iTBS) or sham stimulation. TRD showed a concordant multiscale fronto-limbic metabolic disturbance that converged most consistently on medial prefrontal-basal ganglia circuits and persisted after accounting for depressive severity. Prefrontal stimulation did not globally normalize this metabolic architecture. Instead, 10-Hz rTMS and iTBS converged on the same medial prefrontal-basal ganglia system while selectively reconfiguring distinct subcircuits, with no comparable pattern under sham stimulation. These findings reveal a dissociation between a distributed, relatively stable pathological architecture and a more circumscribed, modifiable circuit. The convergence of resistance-related abnormalities and stimulation sensitivity highlights medial prefrontal-basal ganglia circuits as a candidate framework for biology-informed circuit-based neurostimulation in TRD.

## Introduction

Major depressive disorder (MDD) is a leading cause of disability worldwide.(1) With more than 30% of individuals with MDD having treatment-resistant depression (TRD),(2, 3) defined by an inadequate response to two or more antidepressants,(4, 5) uncovering the neurobiological basis of treatment resistance and developing more effective treatments that act on it are urgently needed.(6, 7) Early PET studies identified prefrontal hypometabolism as a core feature of MDD,(8) a finding subsequently situated within a fronto-limbic framework of reciprocal cortical-limbic dysregulation.(9, 10) Over the past two decades, circuit models of depression have been built largely on resting-state functional MRI (fMRI), highlighting how bottom-up limbic reactivity and deficient top-down frontal inhibition disrupts emotion regulation and salience perception.(6, 11, 12) Precision functional mapping further indicated an almost two-fold expansion of the frontostriatal salience network in depression,(13) pointing to the striatum and its prefrontal connections as a key locus of the disorder.

Resting-state fMRI, however, tracks haemodynamic fluctuations over seconds, whereas [^18^F]fluorodeoxyglucose PET (FDG-PET) integrates glucose uptake over tens of minutes and provides a more direct index of energy expenditure.(14–20) Because approximately three-quarters of cerebral energy consumption supports postsynaptic signalling,(21, 22) and synaptic loss, mitochondrial dysfunction and impaired glycolysis have all been implicated in depression,(23–27) glucose metabolism provides the energetic viewpoint of circuit function. The two modalities therefore carry complementary biological information. Moreover, most studies focus on a single level of brain organization, whereas examine depression across regional, inter-regional and network levels offers a more comprehensive understanding of pathophysiology.(28, 29) Network control theory (NCT) have extended the study of brain energetics beyond regional activity to whole-brain dynamics in depression recently,(30–32) yet these energy indices are derived from mathematical constructs rather than measured metabolism. Metabolism-weighted centrality (MwC) addresses these limitation by weighting each region’s functional connections by the measured metabolism of its partners, but it has not yet been applied to psychiatric disorders.(33) Whether TRD is characterized by metabolic abnormalities across these levels, and whether such abnormalities reflect treatment resistance beyond current depressive severity, remains unknown.

The hypofrontal model in depression provided the biological rationale for repetitive transcranial magnetic stimulation (rTMS) targeting the left dorsolateral prefrontal cortex (DLPFC),(34) a non-invasive intervention approved by the US Food and Drug Administration.(35, 36) Intermittent theta-burst stimulation (iTBS), a time-efficient patterned form of rTMS,(37) has further demonstrated clinical non-inferiority to rTMS.(38–40) Considering that stimulation effects propagate across distributed brain networks beyond the stimulation site, (41), brain stimulation also offers a way to test whether TRD-related circuit abnormalities are modifiable. However, documenting treatment-related changes alone leaves unclear whether the stimulation effect reflects the restorative normalization of TRD, compensatory augmentation, placebo effect or non-specific process. (42–44) Our previous resting-state fMRI study showed that both 10-Hz rTMS and iTBS significantly alter fronto-striatal connectivity, but relationship between these changes and the broader metabolic abnormalities associated with TRD remains uncertain.(45) Notably, identical stimulation delivered to nearby targets embedded in different networks has been shown to produce opposing local metabolic responses, a site-specific distinction particularly captured by PET,(19, 46) suggesting that functional imaging alone may not fully capture how different protocols act on the same circuit, limiting our understanding of the energetic organization underlying TRD and its modulation by neurostimulation.(44, 47)

To better understand the neural circuitry underlying treatment-resistant depression beyond what functional connectivity alone can reveal, we integrated FDG-PET and resting-state fMRI to characterize brain metabolic abnormalities across regional, interregional, and network levels.(19, 28, 33, 48) Specifically, we sought to address three specific questions: (1) What constitutes a reproducible metabolic architecture of TRD? (2) Which circuit abnormalities are associated with treatment resistance beyond current depressive symptom severity? (3) Can these abnormalities be modulated by different brain stimulation protocols? By addressing these questions, we aimed to bridge the gap between the neurobiology of treatment resistance and the development of biology-informed precision brain stimulation.

## Materials and methods

### Participants and Clinical Assessments

A total of 221 participants underwent [¹⁸F]FDG PET/MR imaging and passed imaging quality control. All participants were recruited from Taipei Veterans General Hospital and underwent the same PET/MR scanning protocol. The discovery cohort comprised 25 healthy controls (HCs), 25 patients with non-treatment-resistant depression (nTRD), and 36 patients with treatment-resistant depression (TRD1). To evaluate the reproducibility of the findings, we included an independent TMS cohort of 135 patients with TRD (TRD2) recruited from three separate clinical trials. The TRD2 cohort differed in age and baseline depressive severity from the TRD1 cohort and received ten or twenty sessions of non-invasive brain stimulation. After excluding participants because of insufficient post-treatment FDG-PET data, the longitudinal TRD2 analyses included 44 patients who received 10-Hz rTMS, 44 who received iTBS, and 42 who received sham stimulation. Demographic and clinical characteristics are summarized in Supplementary Table 1. Age, sex distribution, MSM scores and baseline HDRS-17 were comparable among 10-Hz rTMS, iTBS and sham groups (Supplementary Table 2).

Adult patients aged 21-70 diagnosed with MDD based on *Diagnostic and Statistical Manual of Mental Disorders, Fifth Edition (DSM-5) criteria* were recruited. The TRD diagnosis was verified by same senior psychiatrist (CT Li), according to the definition of an inadequate response to at least two different antidepressants administered at adequate doses and for adequate durations.(5, 49) Patients were required to be antidepressant-free for at least 2 weeks prior to the present trial (4 weeks if using Fluoxetine). All recruited patients received baseline examination of psychiatric symptoms and treatment-resistance profiles. Depressive symptoms were assessed using 17-item Hamilton Rating Scale for Depression (HDRS-17) while the degree of treatment-resistance was evaluated using the Maudsley Staging Method (MSM).(4)

For the subset of patients receiving non-invasive neurostimulation, patients were randomized to one of the three treatment groups (group A: iTBS; group B: 10-Hz rTMS; and group C: sham). Randomization was conducted using a computerized random number generator with the block randomization method (block size of 9) by an independent research assistant. To improve the blinding process, a sham coil with similar auditory and somatosensory effects of active stimulation without actual stimulation of the brain was used. While half of the patients in the sham group received the same iTBS parameter stimulation, the other half received the same rTMS parameter stimulation using a sham coil.

This study was performed in accordance with the Declaration of Helsinki and was approved by the Taipei Veterans General Hospital Institutional Review Board (Discovery cohort: 2022-01-002B; TMS cohort: 2018-10-006A, 2021-08-016B, 2021-07-007B). The study was preregistered in the University Hospital Medical Information Network Clinical Trials Registry (UMIN-CTR). Registration number: UMIN000055331, UMIN000044951, UMIN000055955 and UMIN000055340. Informed consent was provided by all the participants.

### Brain Stimulation Protocols in TMS cohort

The 10-Hz rTMS and iTBS interventions were conducted using the Magstim Rapid^2^ stimulator (Magstim Co., Ltd., Whitland, UK) and targeted the left DLPFC through MRI-guided neuronavigation. The rTMS protocol followed FDA-approved parameters of 10-Hz stimulation in four-second trains at 120% resting motor threshold, totaling 3000 pulses per session (2250 s). Following our previously published treatment protocols, the iTBS parameters consisted of three-pulse 50-Hz bursts delivered in two-second trains reaching a total of 1800 pulses (570 s) per session at an intensity of 80% active motor threshold. The TMS cohort comprised participants from three trials. Although the stimulation parameters and MRI-guided neuronavigation were identical across trials, the treatment schedules differed slightly. In the 108D trial (71/130 subjects), patients received two sessions per day over 10 days (dose: 60,000 pulses for 10-Hz rTMS and 36,000 pulses for iTBS). In the 111addon trial (30/130 subjects), patients received one session per day over 20 days (dose: 60,000 pulses for 10-Hz rTMS and 36,000 pulses for iTBS). In the 111C trial (29/130 subjects), patients received one session per day over 10 days (dose: 30,000 pulses for 10-Hz rTMS and 18,000 pulses for iTBS).

During the treatment phase, patients were required to be antidepressant-free. Safety was assessed in every treatment session by recording spontaneous adverse events and inquiring about preidentified symptoms such as seizure, headache and dizziness. If any hypomanic or manic symptoms were observed, treatment was immediately suspended. No manic switches occurred in our study. Follow-up clinical assessments and FDG-PET/MR scanning were conducted 10 days post-treatment to check longitudinal changes.

### Image Acquisition

All images were acquired at Taipei Veterans General Hospital using a GE 3-Tesla SIGNA PET/MR scanner (GE Healthcare Life Sciences, Little Chalfont, UK). Head stabilization was achieved through cushioning, and all participants wore earplugs (29 dB rating) to attenuate noise. All participants fasted for at least 8 h before the PET examination. PET images were acquired 45 min after an intravenous injection of approximately 370 MBq per 70 kg of [^18^F]FDG, while subjects stayed awake in a dimly lit room. All the acquired three-dimensional (3D) PET scan images in time-of-flight mode data were reconstructed into a 256 × 256-mm^2^ matrix and 3D ordered subset expectation maximization algorithm with 5 iterations, 32 subsets, and a 3-mm Gaussian filter. Resting-state functional images were collected using a gradient echo T2* weighted sequence (repetition time [TR] = 2500 ms, echo time [TE] = 30 ms, flip angle = 90°). Forty-seven contiguous horizontal slices parallel to the intercommissural plane (voxel size: 3.5 × 3.5 × 3.5 mm^3^) were acquired and interleaved. In addition, a T1-weighted image was acquired in using FSPGR sequence (BRAVO) with parameters (repetition time, 6.94 ms; echo time, 2.52 ms; inversion time, 450 ms; and flip angle, 12°) with isotropic 1-mm voxels and FOV = 256 × 256 mm^2^.

### Image Preprocessing

T1-weighted images and PET were preprocessed through Computational Anatomical Toolbox (CAT) and Statistical Parametric Mapping (version 7771) within the MATLAB environment (2023b). For each participant, a static PET image was generated by summing 20 motion-corrected PET frames (each for 1 minute). The static PET image was co-registered to the corresponding native-space T1-weighted image. The T1-derived deformation field was subsequently applied to the co-registered PET image to normalize into MNI space. SUVR maps were obtained by dividing the static PET image of each participant by the average FDG uptake in the whole brain gray matter (GM).

Functional images were preprocessed through fMRIprep (version 23.1.4) initially.(50) For each participant, fMRIPrep generated a BOLD reference and performed head-motion estimation, field-map-less susceptibility distortion correction, slice-timing correction and co-registration of the BOLD reference to the corresponding T1-weighted image. Motion-related outliers were identified using framewise displacement (FD). Volumes exceeding an FD of 0.5 mm or a standardized DVARS of 1.5, together with the immediately preceding volume, were flagged for scrubbing. Participants were excluded if the expanded censoring mask encompassed more than 50% of the BOLD volumes in either imaging session. Subsequent denoising, linear detrending and regression were performed using the CONN toolbox (version 25.b).(51) Nuisance regressors generated from fMRIprep included (1) the top five anatomical components extracted separately from white matter and cerebrospinal fluid, (2) the six rigid-body motion parameters and their first derivatives, (3) the mean gray-matter signal, and (4) session-specific effects. (5) a separate spike regressor for scrubbing. Linear detrending was incorporated into nuisance regression. The residual BOLD time series were applied linear detrending and band-pass filtering at 0.01-0.1 Hz. No additional spatial smoothing was applied.

For each participant, the preprocessed SUVR maps and BOLD maps were parceled according to the Automated Anatomical Labeling 3 (AAL3) atlas.(52) The parcellation was filtered with the individual GM probability map to minimize the partial volume effect (GM probability > 0.5). ROIs containing fewer than 30 voxels were excluded. The bilateral substantia nigra pars compacta, pars reticulata, red nucleus, thalamus ventral anterior nucleus, and lateral geniculate nucleus were additionally excluded because insufficient individual gray matter support (less than 80% sessions have adequate GM probability > 0.5), resulting 140 regions. For all participants and sessions, the fMRI signal coverage of 140 regions was more than 0.5. Based on established neuroanatomical knowledge of fronto-limbic circuits,(9, 12) a total of 26 regions of interest (ROIs) were selected a priori, comprising 6 bilateral frontal pairs and 7 bilateral limbic pairs. Frontal regions included: (1) the dorsolateral superior frontal gyrus (SFG), (2) middle frontal gyrus (MFG), (3) dorsomedial prefrontal cortex (dmPFC), (4) ventromedial prefrontal cortex (vmPFC), (5) medial orbitofrontal cortex (mOFC), (6) lateral orbitofrontal cortex (lOFC), As for the limbic ROIs, we selected (7) hippocampus (HPC), (8) parahippocampal gyrus (PHG), (9) amygdala (AMY), along with three basal ganglia regions (10) caudate (CAU), (11) putamen (PUT), (12) pallidum (PAL) and (13) subgenial anterior cingulate cortex (SGC). Mean SUVR values and mean denoised BOLD time series were subsequently extracted from each masked ROI. To examine the relationship between MwC and the sensory-association network hierarchy, median SUVR values and mean denoised BOLD time series were additionally extracted from 360 ROIs defined by the Human Connectome Project (HCP) parcellation.

### Image Analyses

Subsequent analyses were restricted to the 26 fronto-limbic ROI with metabolic architecture dissociating into three components: (1) regional-level metabolic activity (SUVR), (2) inter-regional metabolic connectivity, and (3) network-level metabolic-weighted centrality. Metrics were expressed as deviations from the healthy reference. Our primary aim was to compare metabolic deviation profiles between nTRD and TRD and assess their modulation following brain stimulation. Statistical analyses and visualizations were performed using Python (version 3.13.5). Neuroimaging findings were visualized using BrainNet Viewer (MATLAB), MRIcroGL, Nilearn toolbox (Python) and ENIGMA toolbox. For primary analyses, statistical significance was defined as two-sided *P* < 0.01. A threshold of *P* < 0.05 was used to identify exploratory effects, which were interpreted cautiously.

### Constructing Regional Metabolic Demand and Inter-regional Metabolic Connectivity

Regional metabolic demand was quantified using SUVR standardized against the HC mean and standard deviation (SD) and adjusted for age and sex for each ROI. The resulting 26 regional SUVR deviation scores represented each participant’s deviated distance from the healthy reference.

Metabolic connectivity, the covariance of regional glucose metabolism across individuals, has long been used to infer metabolic coupling between regions,(48, 53–55) was subsequently estimated. We adopted the Reference and Perturbed Network framework with an add-one-participants (AOP) approach,(54, 56–59) yielding an individual-level index of how far a patient’s metabolic profile perturbs the healthy structure. (1) The Reference network (PCC_n_) was constructed using partial Pearson correlations between regional SUVR values across 25 healthy controls, adjusting for age and sex. (2) Each participant was then added separately to the HC sample to generate the Perturbed network (PCC_n+1_). (3) Finally, the individual difference between the Perturbed network and the Reference network was standardized according to the previously published formula.(57) This procedure yielded 168 connections, comprising pairwise links between the 12 frontal and 14 limbic ROIs, with each connection quantifying an individual deviation from the healthy reference metabolic network.

Group-mean heatmaps of regional SUVR and metabolic connectivity deviations were generated for nTRD, TRD1 and TRD2. To investigate metabolic signatures of treatment resistance, regional and edgewise general linear models compared nTRD with TRD1, adjusting for age, sex. Since the marked sample size and age imbalance precluded a direct comparison between nTRD and TRD2, the consistency of TRD metabolic signatures was assessed using Pearson spatial correlations between the mean deviation profiles of the two independent TRD cohorts.(60) Agreement in both direction and magnitude was further quantified using the magnitude-weighted signed Dice similarity coefficient (DSC_weighted_), calculated by doubling the sum of the smaller absolute deviation between cohorts for each feature with concordant directions and dividing this value by the total absolute deviation across all features in both cohorts. The DSC_weighted_ quantified agreement in both direction and magnitude between the TRD1 and TRD2 deviation profiles, with higher values indicating greater concordance. Statistical significance of spatial Pearson coefficient, same direction proportion and DSC_magnitude_ was assessed against structure-preserving permutation test using one-sided *P* < 0.05. Null distributions were generated by permuting anatomical labels while holding the observed deviations fixed.

### Constructing Metabolic-weighted Centrality

We calculated metabolism-weighted centrality (MwC) following the publicly available code accompanying the original MwC study.(33) Six sessions were excluded from MwC analyses because lack of post-treatment fMRI data or of insufficient quality. Usable fMRI data were available for 23 HC, 25 nTRD, and 36 TRD1 participants and for 134 TRD2 participants. The longitudinal analyses including 42 receiving 10-Hz rTMS, 44 receiving iTBS, and 41 receiving sham stimulation with available paired FDG-PET and fMRI data.

In brief, pairwise functional dependence was estimated from regional BOLD time series using bias-corrected Gaussian copula mutual information (GCMI). GCMI values below 0.01 bits were set to zero. Since the individualized structural-connectivity constraints and arterial-input-based quantification of CMRglc were unavailable, our adapted MwC implementation relied on FDG-PET SUVR and normative diffusion-weighted MRI (dMRI), which was derived from 985 healthy adults in the HCP, and the data had been preprocessed and registered into MNI template space.(61) SC was calculated separately using the HCP and AAL3 atlases. ROIs containing fewer than 30 voxels and insufficient GM support for parcellation were excluded, resulting in 64,620 and 9,730 SC matrix elements, respectively. The globally strongest 10% of SC were retained. For each non-isolated target parcel, the retained GCMI weights were normalized to sum to 100, and MwC was calculated as the weighted sum of the median FDG-PET SUVR values of its connected parcels. The SUVR value of the target parcel itself was excluded. Accordingly, MwC reflects the connectivity-weighted metabolic activity of a target region’s neighbors, with higher values indicating greater connectivity to metabolically active partners.

Considering the methodological differences between our MwC implementation and the original formulation, we additionally calculated weighted degree centrality (wDC) as a comparator.(61) For each scan, Pearson correlations were computed, negative correlations and self-connections were set to zero, and the strongest 20% of undirected connections were retained. The wDC of each parcel was defined as the sum of its retained correlation weights. MwC and wDC were subsequently compared in their spatial associations with energy consumption, differentiation across the six Yeo’s unimodal and association networks, and spatial correspondence with Neurosynth cognitive-term maps. Statistical significance for spatial correlations was assessed using 10,000 spin permutations to account for spatial autocorrelation. Finally, deviation of MwC were calculated similar to regional SUVR. Comparison between the nTRD and TRD groups across 26 predefined fronto-limbic ROIs used same GLM adjusted for age, sex.

### Circuit-wide Metabolic Architecture and Stimulation-associated Modulation

To capture the global fronto-limbic metabolic signatures of treatment resistance and treatment-related changes following active brain stimulation, five participant-level indices summarized complementary dimensions of abnormalities relative to the healthy reference. (1) The metabolic balance index (MBI) was calculated as the mean SUVR deviation across the 14 limbic ROIs minus that across the 12 cortical ROIs. Higher values indicated a stronger limbic-over-frontal metabolic shift. (2-4) *D*_SUVR_, *D*_MC_ and *D*_MwC_ represented the root-mean-square magnitude of deviations in regional SUVR across 26 ROIs, metabolic connectivity across 168 fronto-limbic edges, and metabolically weighted centrality across 26 ROIs, respectively. Higher values indicated greater departure from the corresponding healthy profile, irrespective of direction. (5) The composite *D*_Metabolic_ was calculated as the equal-weight mean of the three distance measures after standardization against their respective healthy-reference distributions.

Each index was compared between nTRD and TRD using a same GLM adjusted for age and sex. Changes following active brain stimulation were assessed in the pooled iTBS and rTMS sample using paired *t*-tests of post-treatment versus baseline values. Statistical significance was defined as two-sided *P* < 0.01 for the group comparisons and the paired analyses.

### Exploring Longitudinal Metabolic Changes Following iTBS and rTMS

To determine whether treatment modulated TRD-related metabolic abnormalities, the primary longitudinal analysis examined whether metabolic features changed after active stimulation. Pre-to-post changes in regional SUVR deviations and fronto-limbic metabolic-connectivity deviations were first assessed within the iTBS and 10-Hz rTMS using paired *t*-tests. As a secondary analysis of specificity, features showing significant change within one arm were compared with each of the other two arms using group-by-time interaction models. Sham served as a negative-control reference for placebo responses. Associations with clinical improvement were assessed within the corresponding active arm.

General linear interaction models were constructed to assess whether longitudinal changes differed between groups. Separate models compared 10-Hz rTMS with iTBS, iTBS with sham and rTMS with sham. For each selected feature, post-minus-pre deviations were modelled as a function of treatment group, age and sex, with the group coefficient representing the group-by-time interaction. Clinical relevance was assessed within the corresponding active-treatment arm using partial Spearman correlations between feature changes and HDRS improvement (pre- minus post-) controlling for age and sex.

We hypothesized that brain stimulation-related changes might reflect either restorative normalization or compensatory augmentation.(44) To explore this possibility, we compared the direction of each longitudinal change with the TRD-nTRD baseline difference for the same feature in the discovery cohort. To prevent trivial effects from confounding inferences, both baseline differences and longitudinal changes were considered non-negligible only if they met a threshold of the absolute value of β ≥ 0.2, the deviation from the healthy reference in units of the standard deviation. Among features satisfying this criterion, longitudinal changes opposite in direction to the baseline difference were classified as potentially compatible with restoration. Conversely, we further assumed that changes in the same direction might more plausibly reflect compensatory augmentation only if they were associated with clinical improvement. Changes fitting neither pattern was classified as indeterminate.

### Sensitivity Analysis

To examine whether the identified metabolic signatures were associated with treatment resistance independently of baseline depressive symptom severity, comparisons between the TRD and non-TRD groups were repeated with baseline HDRS-17 score included as an additional covariate, together with age and sex.

In addition, since the TMS cohort pooled three randomized trials that differed in treatment schedule (108D: 20 sessions; 111addon: 20 sessions; 111C: 10 sessions), we repeated the group-by-time interaction models after additionally adjusting for trial. To explore the influence of dose, active-sham differences in the composite of significant features were estimated separately for the 20-session (108D, 111addon) and 10-session (111C) trials, adjusting for age, sex and trial.

## Results

### Metabolic abnormalities in Treatment-resistant Depression

The study design workflow is illustrated in Figure 1.

**Figure 1.**
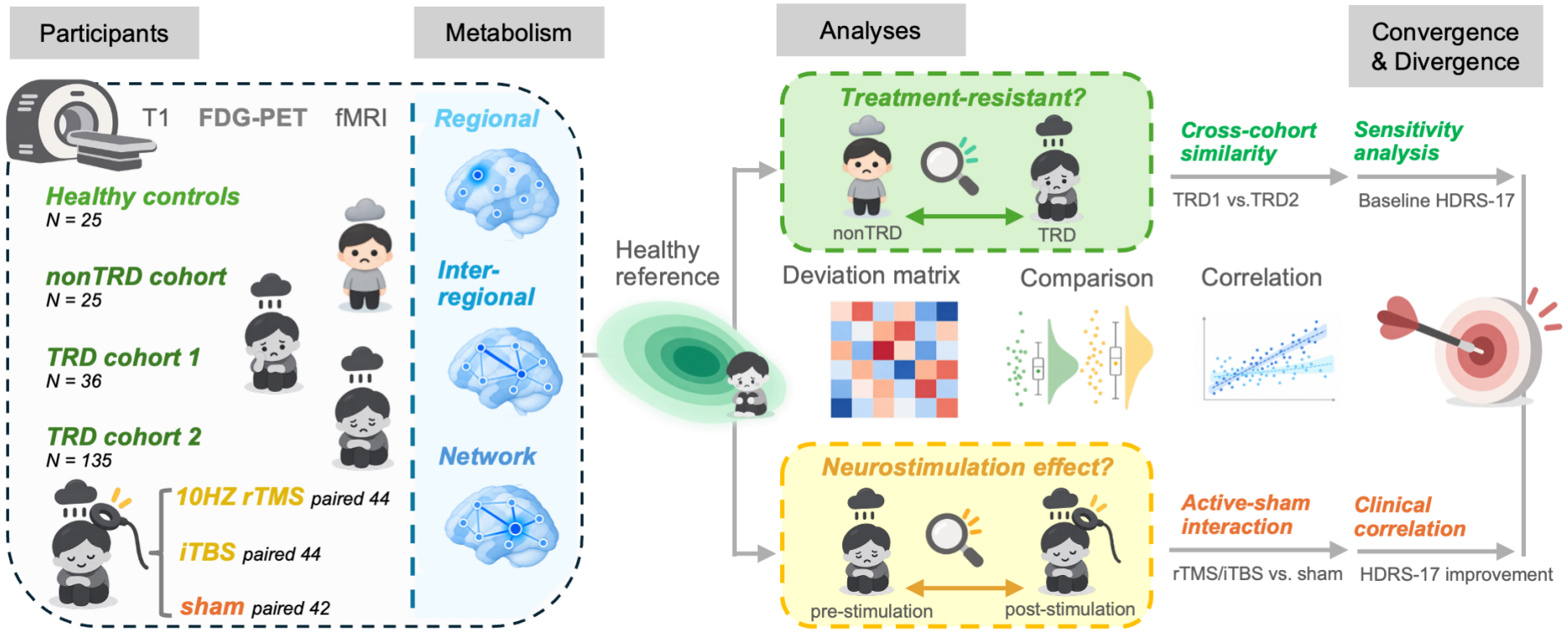
Schematic of the study design. Participants underwent FDG-PET/MR to characterize brain metabolic architecture across regional metabolism, inter-regional metabolic connectivity and network-level centrality. Metabolic features were quantified as deviations from a healthy reference to identify reproducible metabolic abnormalities associated with treatment resistance and longitudinal changes following rTMS and iTBS relative to sham stimulation. Cross-cohort similarity, clinical associations and sensitivity analyses were subsequently used to identify convergent circuits linking TRD pathology to neurostimulation effects.

The findings revealed a shared pattern of increased limbic metabolism and decreased frontal metabolism across two TRD cohorts (Figure 2 A-C.). We then performed a group-level analysis of regional SUVR deviation values using ANCOVA. Compared with the nonTRD groups, TRD groups exhibited significantly increased SUVR in several limbic regions, including bilateral amygdala, bilateral putamen, left pallidum and bilateral parahippocampal gyrus (Supplementary Table 3; *p*<0.01). To further assess the consistency of these findings, we compared the age- and sex-adjusted deviation profiles between the group mean of two TRD cohorts. The two cohorts demonstrated strong concordance in spatial distribution, direction, and magnitude (spatial Pearson correlation r = 0.969, *p_perm_*<0.001; 23/26 ROIs with same direction across cohorts; DSC = 0.769).

**Figure 2.**
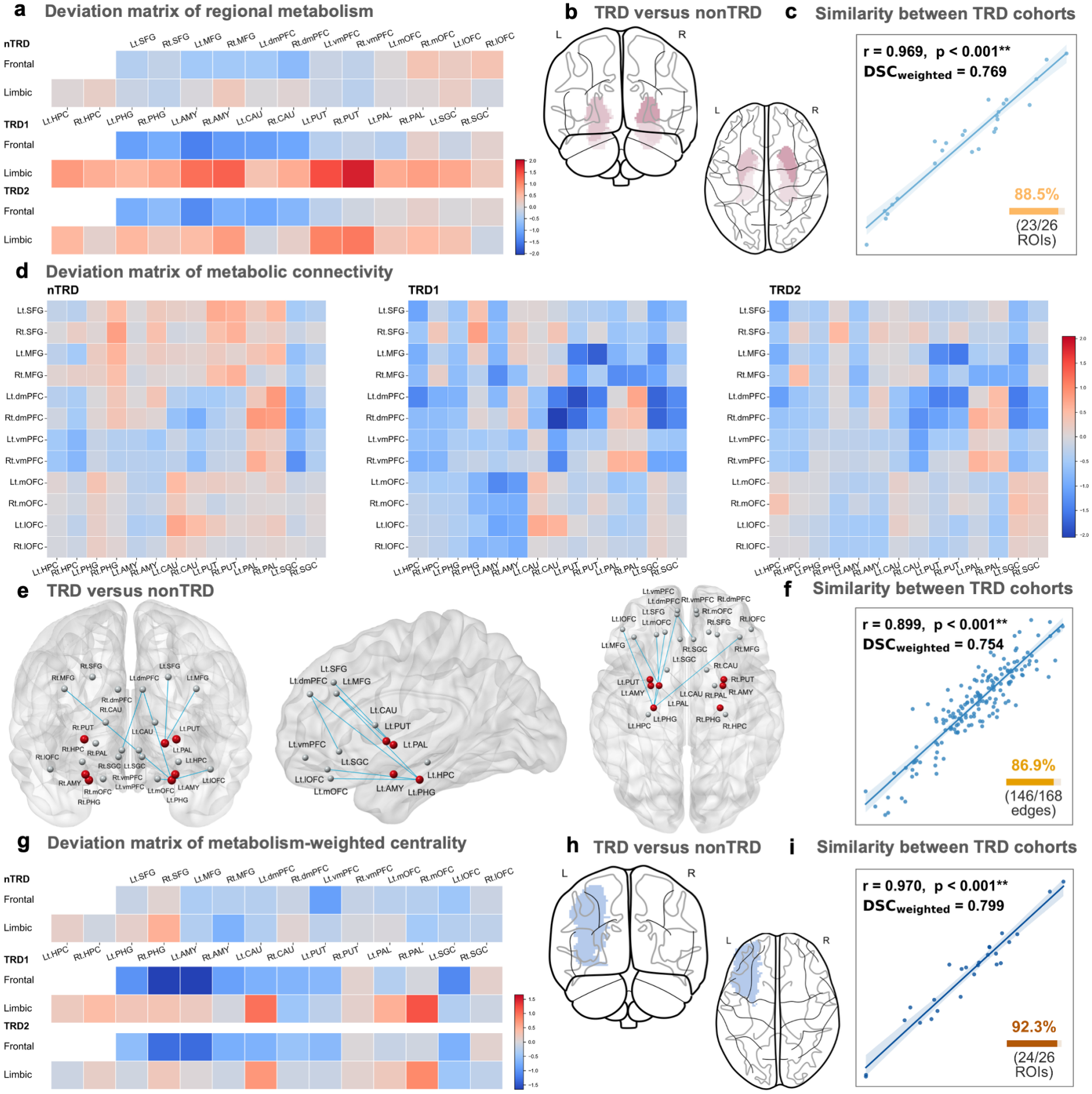
Regional SUVR, inter-regional metabolic connectivity and metabolism-weighted centrality in TRD a-c. Regional metabolism. **a.** Deviation maps of regional metabolism across non-TRD and two TRD cohorts, based on mean standardized age- and sex-adjusted deviation in each fronto-limbic ROIs from a healthy reference. Warm colors indicate positive deviated values; cold colors indicate the opposite. **b.** Statistical comparisons between non-TRD and TRD using general linear model adjusting for age and sex (*p*<0.01, two-tailed). **c.** Spatial similarity between deviation maps of two TRD cohorts. Statistical assessment: spatial Pearson correlation (one-tailed), proportion of same direction and Dice similarity coefficient. **d-f.** Inter-regional metabolic connectivity. **d.** Deviation maps of inter-regional metabolic connectivity across non-TRD and two TRD cohorts, based on mean standardized age- and sex-adjusted deviation in each fronto-limbic edges from a healthy reference. Warm colors indicate higher deviated values; cold colors indicate the opposite. **e.** Statistical comparisons between non-TRD and TRD using general linear model adjusting for age and sex (*p*<0.01, two-tailed). Colors of edge indicate metabolic connectivity; colors of node indicate regional metabolism. **f.** Spatial similarity between deviation maps of two TRD cohorts. **g-i.** Metabolism-weighted centrality. **g.** Deviation maps of metabolism-weighted centrality across non-TRD and two TRD cohorts, based on mean standardized age- and sex-adjusted deviation in each fronto-limbic regions from a healthy reference. **h.** Statistical comparisons between non-TRD and TRD using general linear model adjusting for age and sex (*p*<0.01, two-tailed). **i.** Spatial similarity between deviation maps of two TRD cohorts.

Whereas regional metabolic demand showed opposing patterns across frontal and limbic regions, widespread metabolic hypoconnectivity within this circuits were demonstrated in both TRD cohorts (Figure 2 D-F.). These alterations were particularly evident in connections linking multiple frontal regions with the pallidum and parahippocampal gyri (*P* < 0.01; Supplementary Table 4). The deviation profiles of metabolic connectivity showed significant spatial concordance between the two TRD cohorts (spatial Pearson correlation r = 0.899, *p_perm_*<0.001; 146/168 edges with same direction across cohorts; DSC = 0.754).

Interestingly, although a region’s own metabolic value is not incorporated into the calculation of its MwC, the cortico-limbic patterns of hypo- and hypermetabolism in TRD closely paralleled the corresponding patterns of lower and higher centrality. Figure 2 G-I. showed the difference between nonTRD and TRD in MwC. Compared to nonTRD, TRD exhibited lowered centrality in left middle frontal gyrus (Supplementary Table 5; p<0.01). The deviation profiles of MwC also exhibited highly consistent across TRD cohorts (spatial Pearson correlation r =0.970, *p_perm_*<0.001; 24/26 ROIs with same direction; DSC = 0.799). MwC provides an interpretation that the reduced energetic burden on prefrontal regions is accompanied by the loss of their status as integrative hubs. To assess the contribution of metabolic weighting, we repeated this comparison using classical weighted degree centrality, which did not differ significantly between non-TRD and TRD (Supplementary Results), suggesting that the frontal reduction is not explained by functional connectivity strength alone. We also replicated the advantages of MwC over wDC in healthy controls.

### Circuit-wide Convergence Between TRD-related and Stimulation-related Modulation

Our aims are capturing the circuit-wide metabolic architecture by integrating multi-scale metabolic evidence into five global indices. As shown in Figure 3A and C, TRD was characterized by multiscale disruption encompassing aberrant fronto-limbic imbalance, widespread hypo-metabolic connectivity, reduced metabolism and metabolic-weighted centrality in frontal regions, and elevated metabolism and metabolic-weighted centrality in limbic regions (*p*<0.001 in all global indices except D_MwC_; *p*=0.001 in D_MwC_). Taken together, the five global indices captured a coherent, circuit-wide signature.

**Figure 3.**
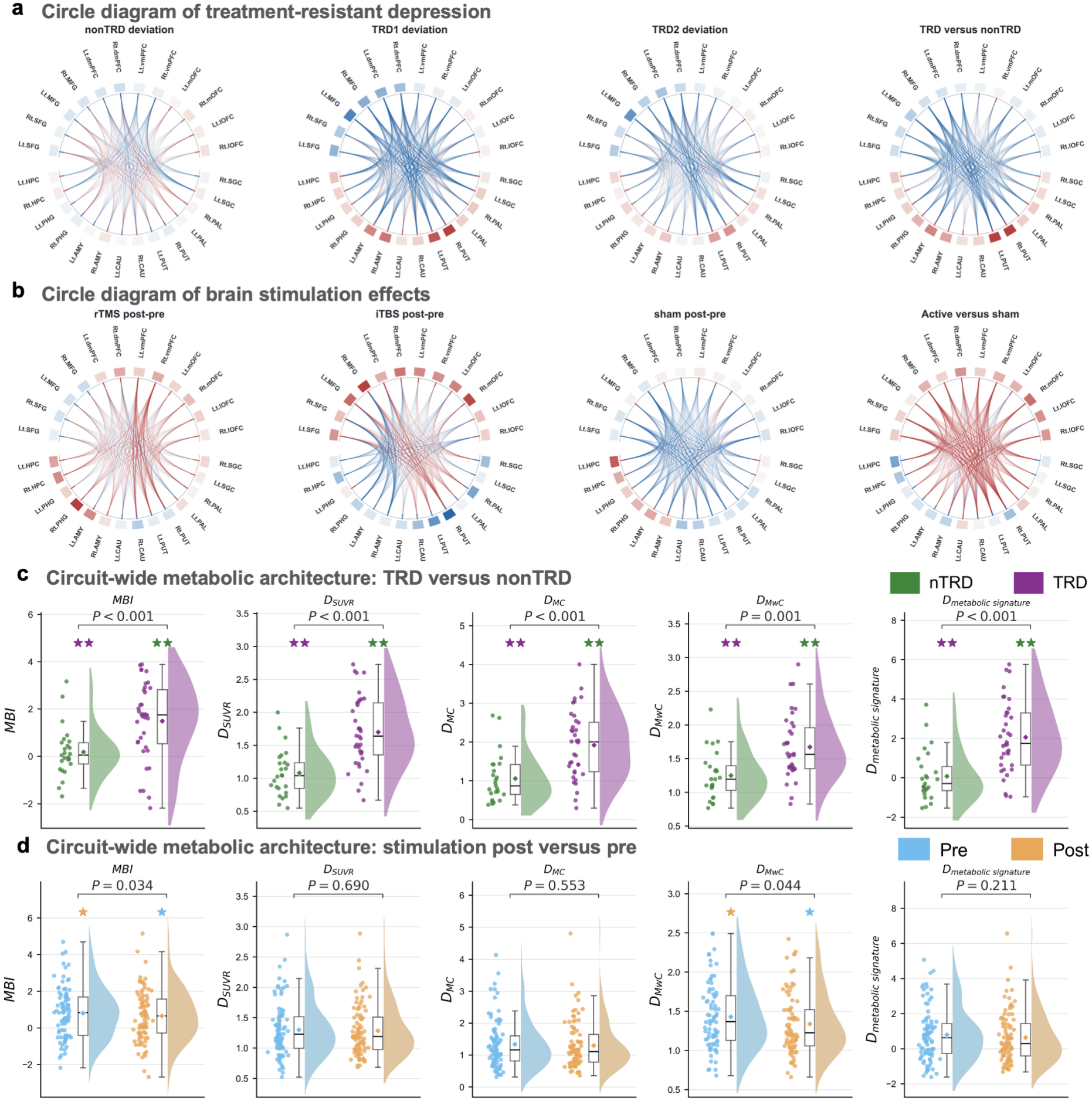
Convergence of treatment-resistant depression and brain stimulation effects in fronto-limbic metabolic signatures. **a.** Circular maps of regional and inter-regional metabolic deviations across non-TRD and two TRD cohorts. Node colors indicate regional metabolic deviations, and edge colors indicate metabolic connectivity deviations. Warm and cool colors indicate positive and negative values, respectively. **b.** Circular maps of mean post-minus-pre changes following rTMS, iTBS and active minus sham stimulation. **c.** Statistical comparisons of five circuit-wide metabolic indices between non-TRD and TRD using general linear models adjusting for age and sex (*p* < 0.01, two-tailed). The metabolic balance index (MBI) represents mean limbic-minus-frontal SUVR deviation. D_SUVR_, D_MC_ and D_MwC_ represent root-mean-square deviations in regional metabolism, metabolic connectivity and metabolism-weighted centrality, respectively. D_metabolic_ represents the equal-weight mean of the three distance measures after standardization against the healthy reference. One, two and three asterisks indicate *p* < 0.05, *p* < 0.01 and *p* < 0.005. **d.** Pre-to-post changes in the five circuit-wide metabolic indices in the pooled rTMS and iTBS groups, assessed using paired-sample *t*-tests.

To determine whether neurostimulation shift this metabolic architecture towards the healthy reference, we examined longitudinal changes following neurostimulation. The findings showed that active stimulation changed metabolic connectivity, shifting several decreased connections in TRD towards normalization (Figure 3B). However, none of the global indices changed significantly (Figure 3D). The global indices summarize deviations across all regions, so changes confined to a small subset of features are necessarily diluted, and the absence of a significant change does not establish that the architecture is unaffected. This dissociation suggests that neurostimulation may modulate specific fronto-limbic connections rather than restoratively reversing the circuit-wide metabolic signatures characteristic of TRD.

### Longitudinal Metabolic Changes Following brain stimulation

To further investigate the effect of brain stimulation, we examined pre-to-post-treatment changes in the iTBS, rTMS, and sham groups. Following 10-Hz rTMS, seven metabolic connections increased, linking the bilateral vmPFC with the right putamen, the right vmPFC with the right putamen, and the left vmPFC with the right caudate, left putamen and right pallidum. Right lateral OFC-right pallidum metabolic connectivity was also increased (*p*<0.01; Figure 4 and Supplementary Table 6). Following iTBS, left dmPFC-right-putamen connectivity increased and right amygdala-right SFG and -right MFG metabolic connectivity decreased within the treatment arm. Moreover, following iTBS, regional SUVR increased in the right medial OFC and decreased in the right SGC (*p*<0.01).

**Figure 4.**
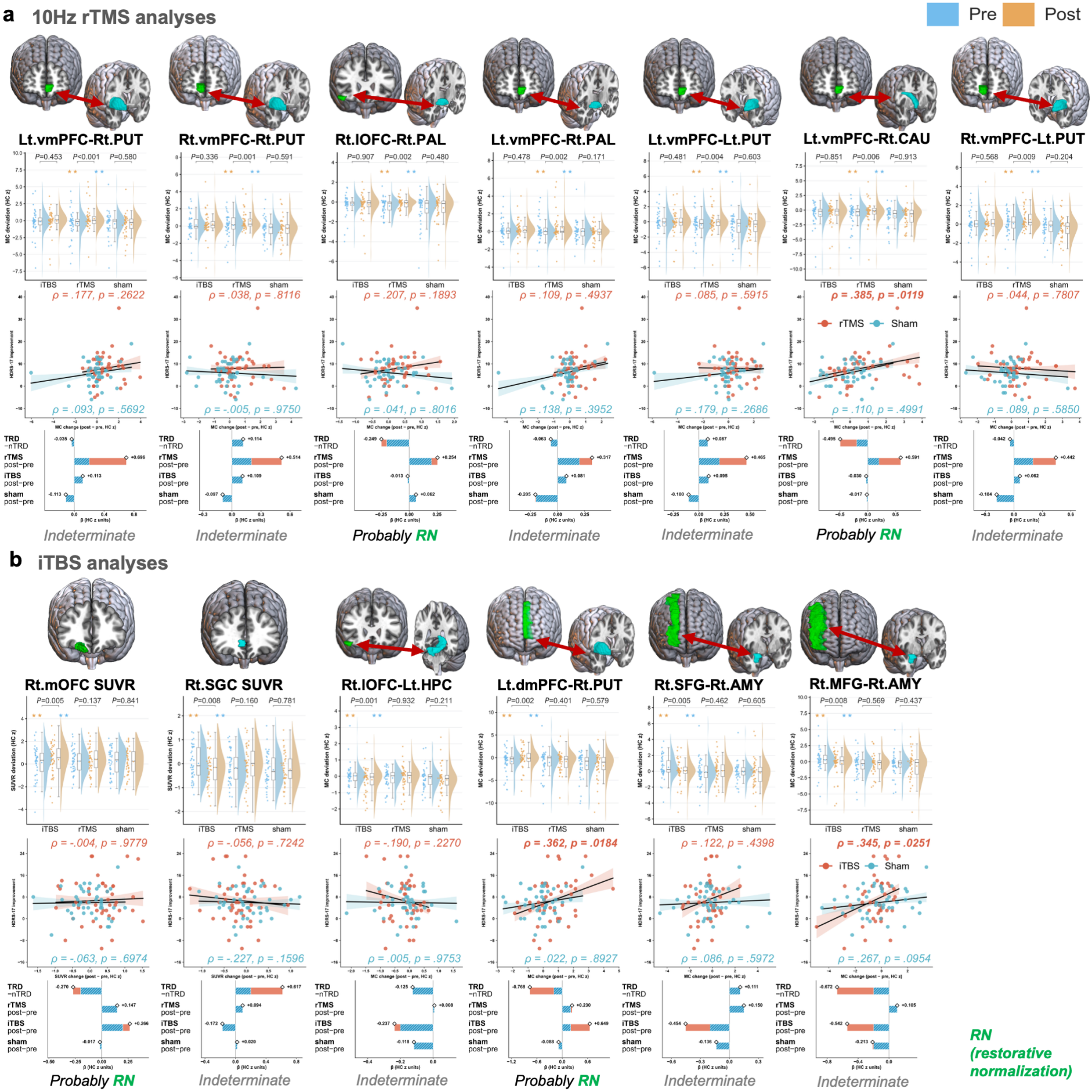
Paired-sample t test, group-by-time interaction and clinical correlation analyses after rTMS and iTBS. **a.** Longitudinal changes and clinical associations following rTMS. Upper panels illustrate the anatomical locations of the connected regions. Upper panels show pre-to-post changes in metabolic connectivity deviations across the iTBS, rTMS and sham groups, assessed using paired-sample *t*-tests (paired *p* < 0.01, two-tailed). Middle panels show associations between metabolic connectivity changes (post-minus-pre) and HDRS-17 improvement (pre-minus-post) within the rTMS group, assessed using partial Spearman correlations adjusting for age and sex. Lower panels show directional interpretation. All values are expressed as β, the deviation from the healthy reference in units of the standard deviation. The TRD bar shows the age- and sex-adjusted TRD-nTRD baseline difference. The rTMS, iTBS and sham bars show the pre-to-post change in each arm. **b.** Corresponding analyses following iTBS using the same statistical approach (paired *p* < 0.01). In **a-b**, dots represent individual participants. In the upper panels, diamonds indicate means, boxes show medians and interquartile ranges, and shaded distributions indicate kernel density estimates. In the middle panels, green lines and gray shading show unadjusted linear fits and their 95% bootstrap confidence intervals for visualization. In the lower panels, hatched blue segments mark the range within 0.2 (below considered negligible), and red segments mark the portion beyond this range. Values at the bar ends give the estimates. Classification. *Probably RN (restorative normalization)*: non-negligible change opposite in sign to a non-negligible TRD-nTRD difference. *Probably CA (compensatory augmentation)*: non-negligible change in the same direction as the TRD-nTRD difference and associated with HDRS-17 improvement within the active arm. *Indeterminate*: neither criterion met.

Several abovementioned metabolic connectivity showed significantly increases after 10-HZz rTMS than after sham, including left vmPFC-right caudate, left vmPFC-left putamen, left vmPFC-right putamen, left vmPFC-right pallidum, right vmPFC-left putamen, right vmPFC-right putamen. Left dmPFC-right putamen metabolic connectivity and right medial OFC SUVR was also increased significantly after iTBS than after sham (both interaction *p*<0.05; Supplementary Table 7), suggesting stimulation-specific modulation beyond non-specific or placebo-related change.

Nevertheless, spatial distributions of iTBS and 10-Hz rTMS differed. iTBS involved the dorsomedial PFC and altered regional metabolism in several regions, whereas 10-Hz rTMS primarily involved the connetion with ventromedial PFC. A greater rTMS-related increase in left vmPFC-right caudate metabolic connectivity was associated with greater HDRS-17 improvement (ρ=0.385, *p*=0.011). After excluding one participant with exceptionally large improvement of rTMS, the change in left vmPFC-rightleft caudate metabolic connectivity was still significantly correlated with clinical improvement. (ρ=0.360, *p*=0.020). Similar associations emerged following iTBS for left dmPFC-right putamen metabolic connectivity (ρ= 0.362, *P* = 0.018).

An exploratory comparison with the TRD-related abnormalities pattern suggested changes probably compatible with restorative normalization in two of the seven 10-Hz rTMS metabolic connections, one of the four iTBS metabolic connections and right mOFC regional SUVR, whereas the other changes remained indeterminate.

### Sensitivity Analyses

To mitigate potential confounding effects related to depressive severity, we conducted the same comparison between nonTRD and TRD by adding baseline HDRS-17 an additional covariate. Higher SUVR remained evident in the right putamen. Lower metabolic connectivity was observed in the right vmPFC-right caudate, left dmPFC-right caudate, left dmPFC-left putamen, right dmPFC-right caudate, right dmPFC-left putamen and right MFG-left parahippocampal gyrus(*p*<0.01; Supplementary Table 8). These findings place the residual group differences within a broader medial prefrontal-basal ganglia system, while the stimulation-associated changes involved partly different connections within that system. Although adjustment attenuated the overall effects, suggesting that depressive severity and treatment resistance are partly intertwined, the persistent medial prefrontal-striatal-pallidal abnormalities may represent a core metabolic correlate of treatment resistance and neurostimulation response.

In TMS cohort, additional adjustment for trial did not alter the stimulation-related changes. Active-versus-sham interaction changed by no more than 0.02 SD, and all interactions that were significant remained so (Supplementary Table 9). In exploratory dose-stratified analyses, the rTMS-associated change was evident in the 20-session trials (*β* = 0.69) but not in the 10-session trial (*β* = 0.11). In contrast, the iTBS-associated change was of similar magnitude after 20 (*β* = 0.32,) and 10 sessions (*β* = 0.41).

**Figure 5.**
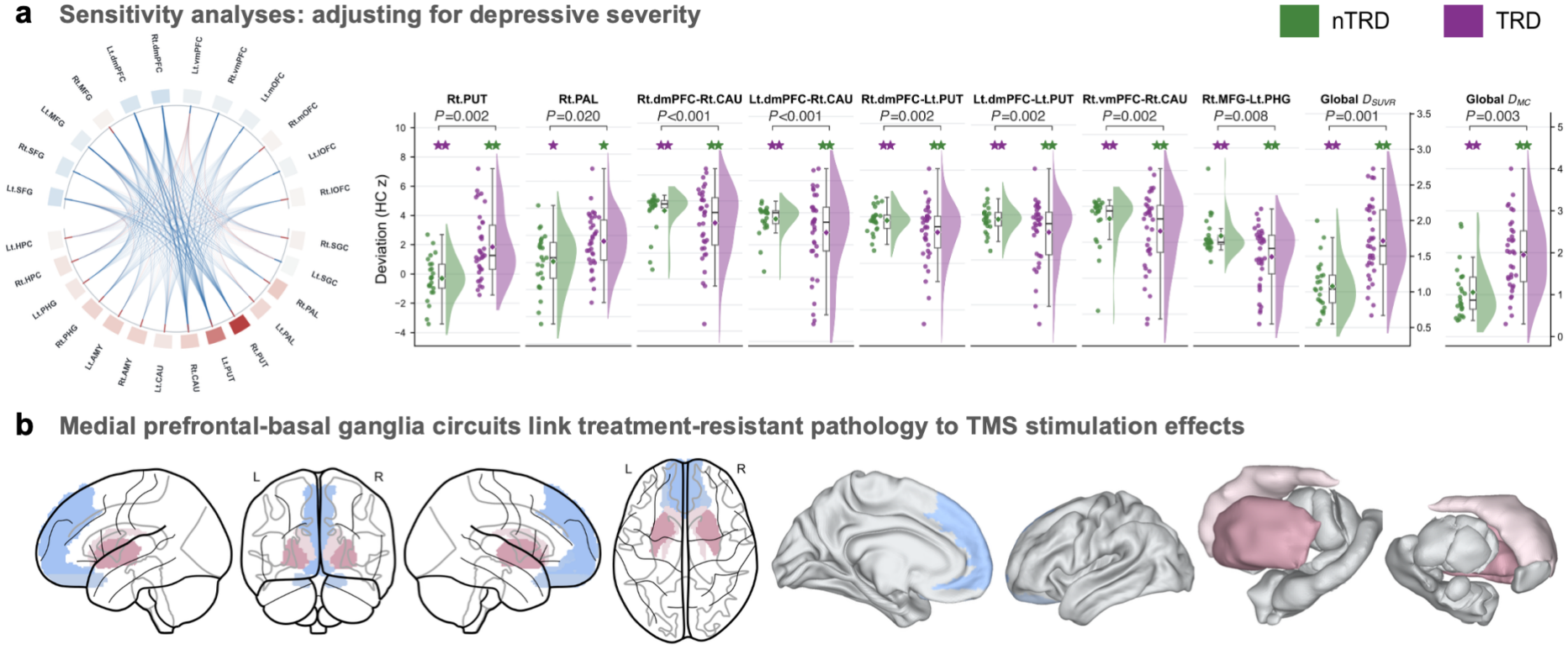
Sensitivity analyses. **a.** Sensitivity analyses comparing non-TRD and TRD after adjustment for baseline HDRS-17. The circular map shows adjusted group differences in regional metabolism (nodes) and metabolic connectivity (edges). Raincloud plots show selected regional, connectivity and MwC deviations. **b.** Convergence of TRD-related metabolic abnormalities and brain-stimulation-associated changes. TRD-related metabolic abnormalities that persisted after adjustment for depressive symptom severity and significant changes observed following iTBS or rTMS converged predominantly within medial prefrontal-basal ganglia circuits, particularly the dorsomedial prefrontal cortex, ventromedial prefrontal cortex, medial orbitofrontal cortex, putamen and pallidum.

## Discussions

By integrating multi-scale evidence from FDG-PET and fMRI acquired on a single hybrid scanner, we delineated the metabolic alterations that distinguish TRD from non-TRD and their modulation after 10-Hz rTMS and iTBS in a sham-controlled design. TRD was characterised by circuit-wide fronto-limbic disturbances comprising an imbalance in regional metabolic activity, widespread reductions in metabolic connectivity and altered metabolism-weighted centrality, and this profile was closely concordant across two independent TRD cohorts. Changes after stimulation were more circumscribed. They did not shift the circuit-wide indices, but involved connections within the same medial prefrontal-basal ganglia loop that carried the TRD-related abnormalities, through partly different connections. Several of these features, namely the loss of prefrontal MwC despite preserved functional centrality and the divergent effects of two protocols, could not have been identified from fMRI alone.

To date, few studies have investigated the metabolic basis of TRD. In this study, regional metabolism decreased in frontal regions and increased in limbic regions in TRD compared with nonTRD. Two features of the result deserve emphasis. First, consistent with the reciprocal dysregulation model of depression and extending our previous observation in medication-resistant patients,(9, 10) TRD showed hypermetabolism in the amygdala, parahippocampal gyrus, putamen and pallidum. However, after adjusting for depressive severity, the most prominent effects emerged in the basal ganglia structures, rather than in classical limbic structures or the direct stimulation target, the dorsolateral PFC. Amygdala metabolism has previously been shown to scale with depressive severity.(9) Our findings accord with this evidence and suggest that metabolism of amygdala and dorsolateral PFC reflects the overall burden of depressive symptoms, which is inherently greater in TRD, rather than treatment resistance itself. Second, the profile was reproduced with high fidelity in an independent TRD cohort that differed in age and symptom severity. Whereas regional metabolism showed bidirectional shifts across frontal and limbic regions, metabolic connectivity deviations were almost uniformly negative across two cohorts. TRD is therefore not simply characterized by excessive activity in some regions and deficient activity in others, but also by disrupted metabolic coordination between frontal and limbic systems.(19, 48, 53, 54)

Although a region’s own metabolism does not enter its metabolism-weighted centrality, prefrontal regions with reduced metabolism also showed reduced MwC. Classical weighted degree centrality, by contrast, did not differ between TRD and non-TRD, suggesting that the overall strength of prefrontal functional coupling was preserved, whereas the regions to which the prefrontal cortex was coupled were less metabolically active. This abnormality was therefore not apparent from either modality alone, only their combination showed that lower prefrontal energetic involvement was accompanied by diminished embedding within metabolically active networks, potentially impairing top-down regulation of limbic regions.(33) Because centrality is a weighted sum of neighbouring regions’ SUVR, the three measures are best regarded as complementary projections of one architecture rather than as three independent disruption.

After controlling for depressive severity, the residual abnormalities were concentrated in connections between ventromedial, dorsomedial PFC regions and the putamen and pallidum, suggesting that prefrontal-basal ganglia circuits is the point where these different metabolic representations converge most robustly. Recurrent medial prefrontal-basal ganglia loops support reward valuation, motivation and action selection beyond motor control.(62–65) This circuit-level disruption may be relevant to reward and motivation deficits, including anhedonia, a core symptom associated with poor treatment response in TRD.(66) During reward processing, effective connectivity from the medial prefrontal cortex to striatum was associated with increased depressive severity.(67, 68) Interestingly, a recent combined PET/fMRI study also converged the altered connectivity between regions of hypo- and hyper-metabolism into frontal-striatal circuits in MDD.(29) TRD is therefore better understood as disruption of a metabolically coordinated prefronto-basal ganglia system than as dysfunction of any isolated frontal or limbic nodes.

### Circumscribed Modulation of Prefrontal-basal ganglia Circuits by Stimulation

The central longitudinal finding is a dissociation. The same five global indices that robustly separated TRD from non-TRD did not shift significantly toward the healthy reference following active stimulation. Yet the absence of global normalization did not imply an absence of biological effect, active stimulation changed a restricted subset of connections that were unaffected under sham. Anatomical synthesis linked these focal changes to the medial prefrontal-basal ganglia circuits implicated in TRD, providing a common circuit framework across disease and treatment maps even when the individual edges did not coincide. Notably, although stimulation targeted the left dorsolateral PFC, the prominent connectivity changes involved medial prefrontal components of the circuits.

Why did stimulation alter specific connections without moving the circuit-wide indices toward healthy pattern? Several changes opposed the baseline TRD-nTRD differences, consistent with restorativc normalization. However, some metabolic connections already elevated in TRD increased further. The fact that TRD-related abnormalities and stimulation-induced changes engaged the same circuit, yet involved distinct sets of connections, further supports the view that the response is not a simple normalization of identical links. This heterogeneity raises the possibility that partial normalization and adaptive compensation coexist,(44, 69) and improvement may involve both reducing abnormalities and reorganizing affected circuits without uniformly returning them toward the healthy reference.(70, 71) Such reorganization could occur within a broader fronto-limbic architecture that changes more slowly, with medial prefrontal-basal ganglia connections remaining modifiable despite persistent circuit-wide abnormalities. This possibility accords with our earlier observation that the overall metabolic pattern remained abnormal even after symptomatic remission,(72) and with evidence that the neurobiological alterations of TRD are stable features rather than transient states.(11) As alternative, the other explanation is that the architecture is state-dependent but that the degree of clinical change achieved over ten or twenty sessions of stimulation in this sample was insufficient to move it.

Although both 10-Hz rTMS and iTBS are conventionally considered excitatory protocols, they were associated with distinct patterns of metabolic change. The observed rTMS pattern emphasized ventromedial PFC metabolic connections with the striatum and pallidum, whereas the iTBS pattern additionally altered regional metabolism, increasing right medial OFC and decreasing right SGC glucose uptake, alongside dorsomedial PFC-putamen metabolic connections. This pattern is biologically plausible considering that baseline prefrontal-striatal functional connectivity predicts antidepressant response to TMS,(73) and our own sham-controlled rs-fMRI study found that both rTMS and iTBS increase fronto-striatal connectivity, with greater increases associated with better improvement.(45) Furthermore, a recent meta-analysis reported a small but significant effect of rTMS on anhedonia.(66) Whether the modulation of medial prefrontal-basal ganglia circuits relating to hedonic function requires confirmation. It is worth noting that no comparable pattern emerged under sham, since placebo responses in neuromodulation trials are large and accompanied by measurable brain changes.(42, 43) The distinct ventromedial and dorsomedial pattern after rTMS and iTBS further suggest that this modifiable substrate is a set of circuit components differentially engaged by stimulation pattern, consistent with theta-burst and conventional rTMS engaging partly distinct glutamatergic and GABAergic plasticity mechanisms.(37, 74) Exploratory dose-stratified analyses suggested that the rTMS-associated vmPFC-basal ganglia changes were largely confined to trials delivering 20 sessions, whereas the iTBS-associated dmPFC-centered change was already evident after 10 sessions.

### From an Abnormal Circuit to a Treatment-Relevant Target

The subgenual cingulate cortex has long been central to connectivity-guided TMS targeting models, with stronger anticorrelation between stimulation sites and the SGC associated with greater antidepressant efficacy.(75, 76) Nevertheless, recent prospective and multisite work suggests that SGC connectivity alone may not fully explain the therapeutic mechanisms of dorsolateral PFC stimulation,(77, 78) and the SGC has also not consistently emerged as a core locus of TRD pathology in either functional or structural MRI studies.(6, 11) These SGC-related changes, however, were less consistently supported by group-by-time interactions than the prefrontal-basal ganglia effects.

This study may inform the design of stimulation strategies. Current targeting approaches largely ask which cortical site is optimally connected to a therapeutic downstream region such as the SGC.(47, 75, 79) Our results raise a complementary consideration, namely whether a circuit is both reproducibly abnormal in TRD and accessible to modulation. Generating convergent evidence, we suggest that medial prefrontal-basal ganglia circuits met both criteria and may therefore be regarded as a candidate target from a metabolic perspective. A recent prospective head-to-head trial reported that rTMS targeting the dorsolateral PFC and dorsomedial PFC produced comparable improvements in depressive symptoms, with dmPFC stimulation yielding greater improvements in anxiosomatic symptoms.(80) Subsequential dual site rTMS targeting both the dorsolateral PFC and medial PFC may potentially represent a cost-effective strategy with greater therapeutic efficacy.(81) Whether stimulation targets chosen to maximize engagement of this circuit, or protocols extended in duration, produce larger and more sustained metabolic modulation is a testable hypothesis.

Beyond group-level effects, our data highlight inter-individual variability. Since each metric was expressed as a patient’s deviation, both abnormalities and treatment-related change could be quantified at the individual level, and for every stimulation-related feature the between-participant variability of change exceeded the mean change. Such heterogeneity in the location and degree of circuit abnormalities may contribute to the variable clinical response to 10-Hz rTMS and iTBS and argues against a one-size-fits-all protocol. Individual metabolic-functional profiles of the medial prefrontal-basal ganglia circuit could help determine which patients, targets or protocols are most likely to engage the abnormal circuit. Given that such profiles are high-dimensional and span imaging modalities, artificial intelligence trained on larger multimodal datasets may be well suited to integrating them into individualized predictions of stimulation response and target selection.(82)

### Limitations

The present study has several limitations. First, the sample sizes, although substantial for a PET study, were modest for the number of features examined. The circuit-level and cross-cohort results are more reliable than any individual edge and larger sample sizes may produce more robust results. Second, the non-TRD group was minimally symptomatic at imaging, so treatment resistance and current severity are confounded in the primary comparison. The sensitivity analysis bounds this confound but cannot remove it. Third, our two TRD cohorts were compared against the same healthy reference, and TRD2 was significantly younger than other groups. External validation with independently reference participants is needed. Fourth, metabolic connectivity constructs from group-level information may attenuate the individualized variation. Finally, follow-up imaging was acquired ten days after treatment, so later metabolic changes and their relationship to sustained clinical outcome could not be assessed.

### Summary

By integrating FDG-PET and resting-state fMRI, this study provide insight into the metabolic basis across levels of brain organization underlying treatment-resistant depression and brain stimulation effect. Disrupted medial prefrontal-basal ganglia circuitry emerged as the point where TRD pathology converges after adjustment for symptom severity. Although this architecture remained largely stable over ten or twenty sessions of active stimulation, rTMS and iTBS each produced distinct, reproducible changes within that same circuit. The translational value of these findings lies in linking a TRD-associated circuit to a measurable response to brain stimulation, thus contributing to design and evaluate individualized precision brain stimulation.

## Data availability

All deidentified data required for reproducing our findings have been publicly available, including the data for visualizing main figures and tables (https://github.com/Agomelatine1120/TRD_Metabolism). Normative DTI dataset (https://springernature.figshare.com/articles/dataset/dTOR-985_structural_connectome/24172347).

## Code availability

To enhance reproducibility, the code used to generate the results, figures and tables reported in this study is available in https://github.com/Agomelatine1120/TRD_Metabolism.

Functional MRI preprocessing used fMRIprep (https://fmriprep.org/en/stable/) and CONN toolbox (https://web.conn-toolbox.org). Figures and brain map were created using Nilearn (https://nilearn.github.io/stable/index.html), BrainNet Viewer and MRIcronGL (https://www.nitrc.org/projects/bnv/; https://www.nitrc.org/projects/mricrogl/), and the ENIGMA Toolbox (v2.0.1; https://github.com/MICA-MNI/ENIGMA).

Parcellation used AAL3 atlas (https://www.oxcns.org/aal3.html). Code to construct metabolism-weighted connectome was from the original article of PNAS (https://github.com/NeuroenergeticsLab/metabolism_weighted_centrality).

## Acknowledgements

We would like to express our gratitude to all the patients who participated in this study and the research assistants for their help in data collection. Special thanks to Haitaipig for her constant support.

## Author Contributions

YZL designed the study, preprocessed and analyzed the data and wrote the original manuscript. CTL and YFW collected the data. CWH performed the quality control and check the code. CWH, YTL, LHC, CTL and CPL reviewed and edited the manuscript. CTL and CPL provided funding.

