## Supplementary material for "Metabolic architecture in treatment-resistant depression and brain stimulation effects converge on medial prefrontal-basal ganglia circuits"

### Supplementary Results

### Metabolic-weighted Centrality

As introduced by Ashrafi et al., metabolic weighted centrality maps brain connectivity in relation to energy expenditure, provides a more accurate representation for high-ordered cognition and disease vulnerability. We reproduced this framework in 23 HCs. Despite minor methodological differences from the original approach, MwC outperformed classical degree centrality in the associations with energy consumption, the sensory-association network axis and higher-order functions (top: memory, attention, cognition versus motor, action, visual), supporting its value in subsequent analyses.

Moreover, regions with higher MwC showed greater amyloid deposition than regions with higher classical degree centrality, suggesting potential vulnerability to neurodegeneration.

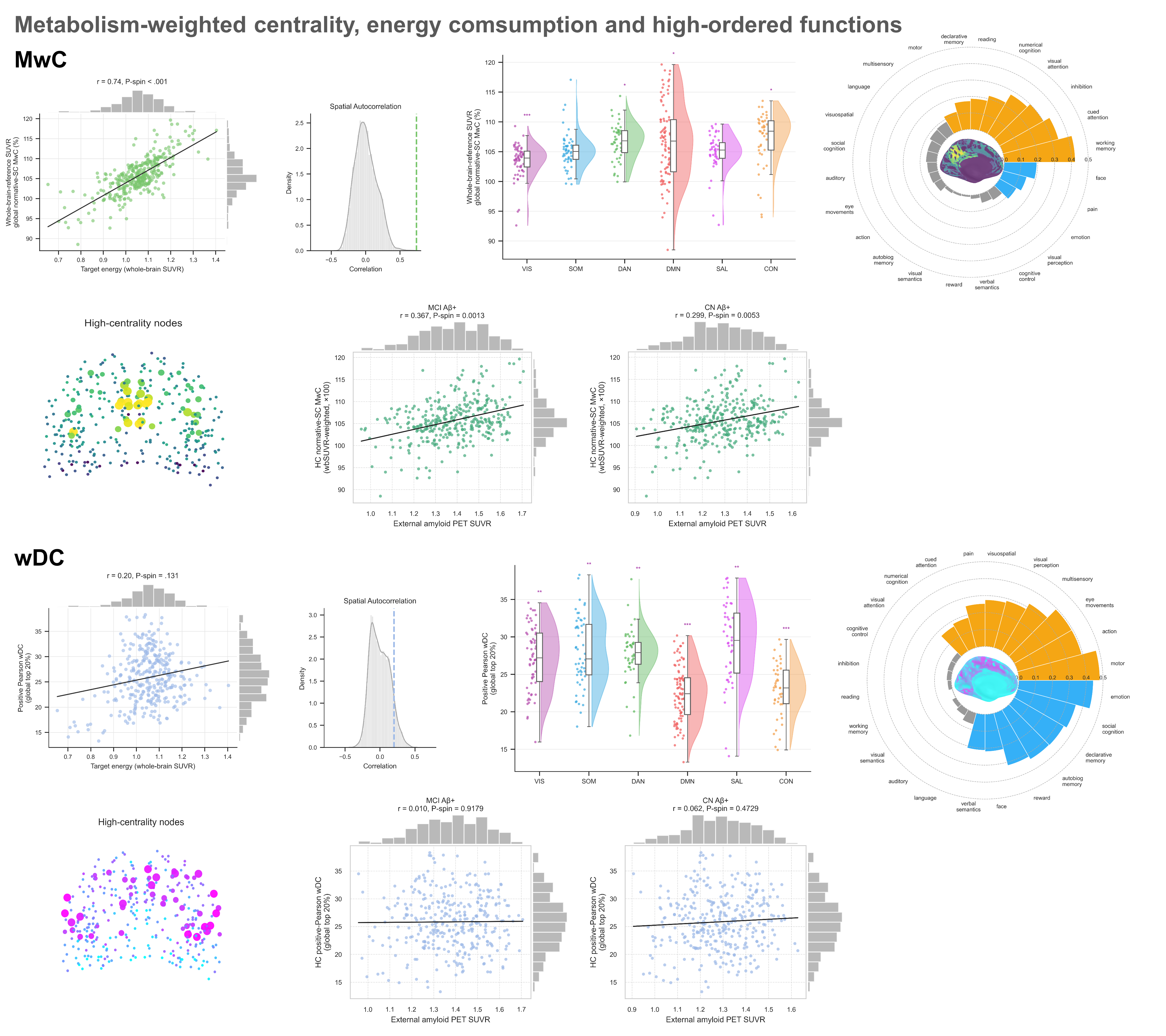

### Comparison between MwC and wDC

MwC and its purely functional counterpart, wDC, yielded divergent results. In TRD, MwC was reduced across the frontal cortex, reaching significance in the left MFG (*p*<0.01). Limbic MwC was also borderline higher, most prominently bilateral pallidum and amygdala (*p*<0.05). By contrast, wDC did not differ significantly in any frontal or limbic region.

Relative to sham, both protocols increased frontal MwC, opposite in direction to the reduction observed in TRD. The two protocols converged on the left dmPFC and left vmPFC, with additional decreases in the bilateral amygdala after iTBS. iTBS further increased MwC in the right SFG. wDC changes were instead centred on the left putamen and right pallidum, with effects limited to rTMS. The frontal increase after stimulation was thus largely specific to MwC, indicating a shift of frontal coupling towards metabolically active partners rather than a general gain in functional connectivity strength.

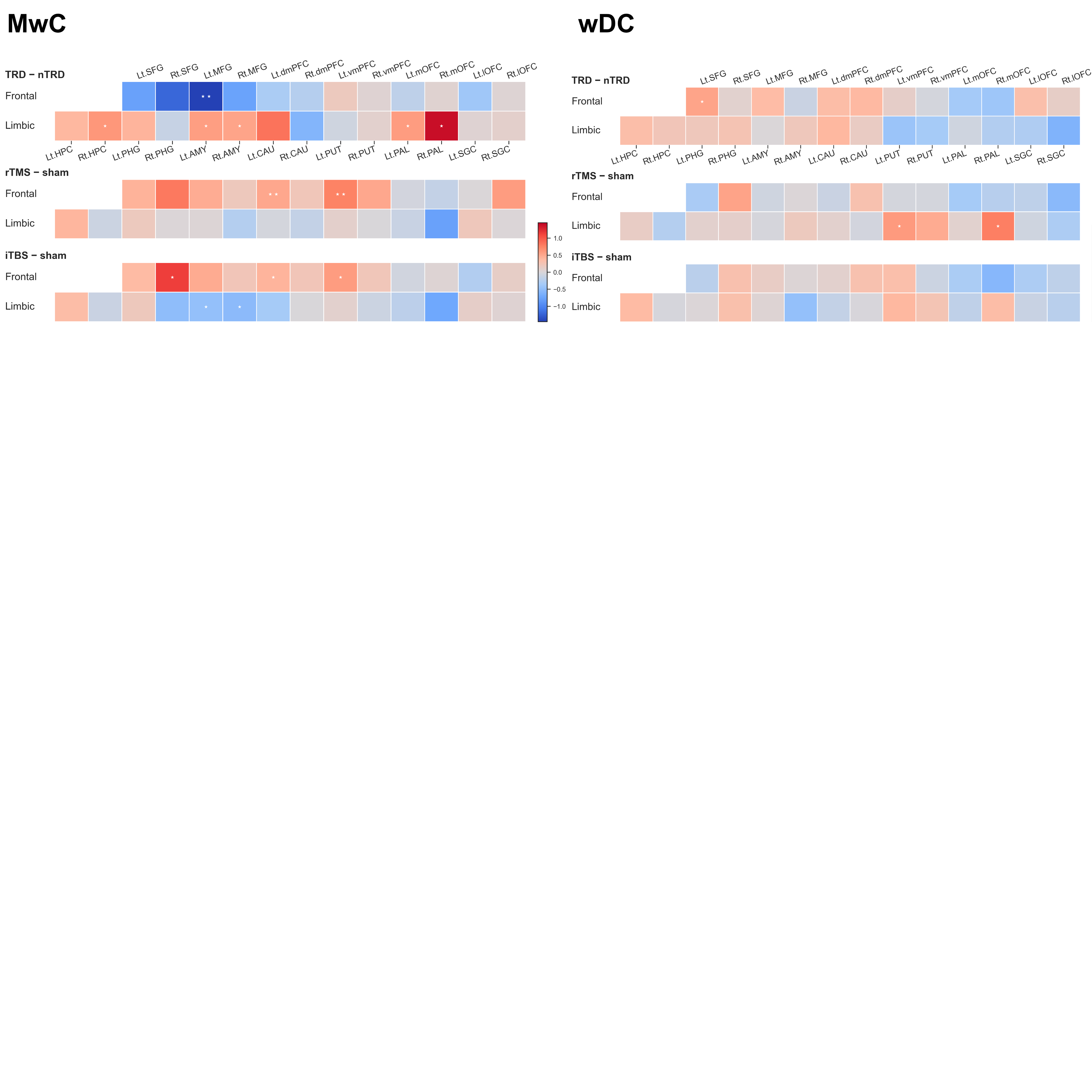

One and two asterisks indicate *p* < 0.05 and *p* < 0.01, respectively (uncorrected).

### Supplementary Tables

**Table 1. Baseline demographic and clinical characteristics**

|  | **HC** | **nTRD** | **TRD1** | **TRD2** | ***p-value in HC, nTRD and TRD1; (TRD1 versus TRD2)*** |
| --- | --- | --- | --- | --- | --- |
| Numbers | 25 | 25 | 36 | 135 |  |
| Age, years | 50.40 (17.45) | 54.20 (12.58) | 44.67 (17.46) | 38.67 (14.02) | 0.0752; (0.0632) |
| Female, n (%) | 15 (60.00%) | 14 (56.00%) | 26 (72.22%) | 90 (66.67%) | 0.3823; (0.6883) |
| Education, years | 14.56 (3.62) | 13.44 (3.86) | 13.31 (3.35) | 14.56 (2.83) | 0.3772; (0.0498) |
| Baseline HDRS-17 | — | 3.72 (3.22) | 16.31 (7.78) | 23.39 (5.31) | <0.0001; (<0.0001) |
| MSM-T | — | 0.92 (0.28) | 2.09 (0.85) | 1.84 (1.01) | <0.0001; (0.1574) |
| MSM total score | — | 4.44 (1.53) | 8.03 (1.82) | 7.88 (1.85) | <0.0001; (0.6731) |

**Table 2. Characteristics of the paired PET cohort by stimulation group**

|  | **rTMS** | **iTBS** | **sham** | ***p-value*** |
| --- | --- | --- | --- | --- |
| Numbers | 44 | 44 | 42 |  |
| Age, years | 37.98 (11.68) | 38.43 (15.47) | 39.45 (15.41) | 0.8873 |
| Female, n (%) | 30 (68.18%) | 30 (68.18%) | 29 (69.05%) | 0.9951 |
| Education, years | 14.61 (2.42) | 14.48 (2.44) | 14.76 (3.43) | 0.8947 |
| Baseline HDRS-17 | 23.34 (4.98) | 23.68 (5.45) | 22.52 (5.06) | 0.5689 |
| MSM-T | 1.95 (1.10) | 1.89 (0.92) | 1.71 (1.07) | 0.5412 |
| MSM total score | 8.11 (1.81) | 7.86 (2.02) | 7.67 (1.76) | 0.5398 |
| HDRS-17 reduction | 7.95 (6.54) | 6.75 (8.00) | 5.93 (5.09) | 0.3687 |

**Table 3. nTRD versus TRD: regional SUVR**

Significant level: uncorrected p<0.01

| **Regional SUVR** | | | | |
| --- | --- | --- | --- | --- |
| **Feature** | **nTRD mean deviation** | **TRD1 mean deviation** | **t** | ***p-value*** |
| Lt.AMY | -0.0166 | 1.2209 | 4.2995 | <0.0001 |
| Rt.PUT | -0.2965 | 1.8255 | 3.9456 | 0.0002 |
| Lt.PAL | -0.0162 | 0.6814 | 3.2232 | 0.0021 |
| Rt.AMY | 0.2858 | 1.3305 | 3.0957 | 0.0030 |
| Lt.PUT | -0.1639 | 1.4993 | 2.8683 | 0.0058 |
| Lt.PHG | -0.1613 | 0.5466 | 2.8670 | 0.0058 |
| Rt.PHG | -0.2586 | 0.6944 | 2.7570 | 0.0078 |

**Table 4. nTRD versus TRD: metabolic connectivity**

Significant level: uncorrected p<0.01

| **Metabolic connectivity** | | | | |
| --- | --- | --- | --- | --- |
| **Feature** | **nTRD mean deviation** | **TRD1 mean deviation** | **t** | ***p-value*** |
| Lt.MFG–Lt.PAL | 0.3364 | -0.8331 | -3.3969 | 0.0012 |
| Rt.MFG–Lt.PHG | 0.1825 | -0.7131 | -3.0765 | 0.0032 |
| Lt.SFG–Lt.PAL | 0.2631 | -0.5496 | -3.0505 | 0.0035 |
| Lt.mOFC–Lt.PHG | 0.3831 | -0.4530 | -3.0239 | 0.0037 |
| Lt.dmPFC–Rt.SGC | -0.2777 | -1.3392 | -2.8909 | 0.0054 |
| Lt.dmPFC–Lt.PHG | -0.0042 | -0.8575 | -2.8319 | 0.0064 |
| Lt.lOFC–Lt.PHG | 0.1619 | -0.3985 | -2.6718 | 0.0098 |

**Table 5. nTRD versus TRD: metabolic-weighted centrality**

Significant level: uncorrected p<0.01

| **Metabolic-weighted centrality** | | | | |
| --- | --- | --- | --- | --- |
| **Feature** | **nTRD mean deviation** | **TRD1 mean deviation** | **t** | ***p-value*** |
| Lt.MFG | -0.3372 | -1.6557 | -2.8306 | 0.0064 |

**Table 6. Longitudinal paired-sample t-test**

| **Within-arm paired comparisons** | | | | | |
| --- | --- | --- | --- | --- | --- |
| **Feature** | **Pre** | **Post** | **Cohen’s dz** | **Post-pre t** | **Paired p-value** |
| **10HZ-rTMS** | | | | | |
| Lt.vmPFC–Rt.PUT | -0.43 (1.91) | 0.27 (1.76) | 0.62 | 4.09 | 0.0002* |
| Rt.vmPFC–Rt.PUT | 0.09 (1.25) | 0.60 (1.09) | 0.51 | 3.36 | 0.0016* |
| Rt.lOFC–Rt.PAL | -0.41 (0.77) | -0.16 (0.51) | 0.48 | 3.19 | 0.0027* |
| Lt.vmPFC–Rt.PAL | 0.12 (1.28) | 0.44 (1.46) | 0.48 | 3.18 | 0.0027* |
| Lt.vmPFC–Lt.PUT | -0.41 (1.72) | 0.06 (1.51) | 0.45 | 2.98 | 0.0048* |
| Lt.vmPFC–Rt.CAU | -0.87 (2.04) | -0.28 (1.88) | 0.43 | 2.88 | 0.0061* |
| Rt.vmPFC–Lt.PUT | 0.07 (1.21) | 0.51 (0.98) | 0.41 | 2.71 | 0.0095* |
| **iTBS** | | | | | |
| Rt.mOFC SUVR | 0.12 (1.38) | 0.39 (1.41) | 0.44 | 2.89 | 0.0060* |
| Rt.SGC SUVR | 0.01 (0.67) | -0.16 (0.76) | -0.42 | -2.77 | 0.0083* |
| Rt.lOFC–Lt.HPC | 0.02 (0.71) | -0.22 (0.78) | -0.50 | -3.30 | 0.0019* |
| Lt.dmPFC–Rt.PUT | -0.86 (2.38) | -0.21 (2.29) | 0.50 | 3.29 | 0.0020* |
| Rt.SFG–Rt.AMY | 0.49 (1.40) | 0.03 (1.50) | -0.44 | -2.94 | 0.0052* |
| Rt.MFG–Rt.AMY | 0.27 (1.77) | -0.27 (1.98) | -0.42 | -2.76 | 0.0084* |

**Table 7. Group-by-time interaction**

| **Age- and sex-adjusted group-by-time interactions** | | | | | |
| --- | --- | --- | --- | --- | --- |
| **Feature** | **Sham Cohen’s dz** | **Between active arms β** | **p-value** | **Active-sham β** | **p-value** |
| **10HZ-rTMS versus iTBS and sham** | | | | | |
| Lt.vmPFC–Rt.PUT | -0.09 | 0.58 | 0.0126* | 0.80 | 0.0037* |
| Rt.vmPFC–Rt.PUT | -0.08 | 0.40 | 0.0353* | 0.60 | 0.0128* |
| Rt.lOFC–Rt.PAL | 0.11 | 0.27 | 0.0598 | 0.19 | 0.1165 |
| Lt.vmPFC–Rt.PAL | -0.21 | 0.24 | 0.1183 | 0.52 | 0.0045* |
| Lt.vmPFC–Lt.PUT | -0.08 | 0.37 | 0.0803 | 0.57 | 0.0258* |
| Lt.vmPFC–Rt.CAU | -0.02 | 0.61 | 0.0185* | 0.58 | 0.0250* |
| Rt.vmPFC–Lt.PUT | -0.20 | 0.38 | 0.0586 | 0.63 | 0.0053* |
| **iTBS versus 10HZ-rTMS and sham** | | | | | |
| Rt.mOFC SUVR | -0.03 | 0.12 | 0.3826 | 0.28 | 0.0271* |
| Rt.SGC SUVR | 0.04 | -0.27 | 0.0035* | -0.19 | 0.0504 |
| Rt.lOFC–Lt.HPC | -0.20 | -0.24 | 0.0404* | -0.12 | 0.3068 |
| Lt.dmPFC–Rt.PUT | -0.09 | 0.42 | 0.2114 | 0.73 | 0.0055* |
| Rt.SFG–Rt.AMY | -0.08 | -0.60 | 0.0212* | -0.32 | 0.2915 |
| Rt.MFG–Rt.AMY | -0.12 | -0.65 | 0.0183* | -0.32 | 0.3449 |

**Table 8. Adjusting for baseline depressive severity**

Covariates: age, sex, and baseline HDRS-17.

Significance threshold: uncorrected p<0.01 for all three modalities; p<0.05 also shown as exploratory findings.

| **Baseline HDRS-adjusted analyses** | | | | |
| --- | --- | --- | --- | --- |
| **Feature** | **nTRD mean deviation** | **TRD1 mean deviation** | **t** | ***p-value*** |
| **Regional SUVR** | | | | |
| Rt.PUT | -0.2965 | 1.8444 | 3.2284 | 0.0021 |
| Rt.PAL | 0.0412 | 0.7833 | 2.3947 | 0.0201 |
| Lt.PUT | -0.1639 | 1.5085 | 2.0520 | 0.0449 |
| **Metabolic connectivity** | | | | |
| Rt.dmPFC–Rt.CAU | -0.9217 | -2.1048 | -3.8170 | 0.0003 |
| Lt.dmPFC–Rt.CAU | -0.4732 | -1.5382 | -3.7071 | 0.0005 |
| Rt.dmPFC–Lt.PUT | -0.4049 | -1.6757 | -3.2639 | 0.0019 |
| Rt.vmPFC–Rt.CAU | -0.6854 | -1.3766 | -3.2312 | 0.0021 |
| Lt.dmPFC–Lt.PUT | -0.4951 | -1.9354 | -3.2231 | 0.0021 |
| Rt.MFG–Lt.PHG | 0.1825 | -0.7173 | -2.7589 | 0.0079 |
| Lt.dmPFC–Lt.PHG | -0.0042 | -0.8537 | -2.3396 | 0.0230 |
| Rt.vmPFC–Lt.PHG | -0.1555 | -0.3061 | -2.3370 | 0.0231 |
| Lt.SFG–Rt.PUT | 0.6113 | -0.4385 | -2.2765 | 0.0267 |
| Rt.SFG–Lt.PHG | 0.0498 | -0.4617 | -2.2616 | 0.0277 |
| Rt.dmPFC–Lt.PHG | 0.0625 | -0.6196 | -2.2580 | 0.0279 |
| Rt.MFG–Lt.PUT | 0.4488 | -1.0258 | -2.1253 | 0.0381 |
| Lt.MFG–Lt.PHG | 0.2326 | -0.6633 | -2.1135 | 0.0391 |
| Rt.dmPFC–Rt.PUT | -0.1986 | -1.0435 | -2.0485 | 0.0453 |
| Lt.SFG–Rt.PAL | 0.5482 | -0.1317 | -2.0437 | 0.0458 |
| Lt.MFG–Rt.PAL | 0.5172 | -0.5120 | -2.0343 | 0.0468 |
| **Metabolic-weighted centrality** | | | | |
| **No findings with uncorrected p below 0.05.** | | | | |

**Table 9. Adjusting for trial in TMS cohort**

Covariates: age and sex, with or without trial (108D, 111add_on, 111C).

Significance threshold: uncorrected p<0.05.

| **Trial-adjusted group-by-time interactions** | | | | |
| --- | --- | --- | --- | --- |
| **Feature** | **Active-sham β (age, sex)** | **p-value** | **Active-sham β (age, sex, trial)** | **p-value** |
| **10HZ-rTMS versus sham** | | | | |
| Lt.vmPFC–Rt.PUT | 0.80 | 0.0037* | 0.80 | 0.0040* |
| Rt.vmPFC–Rt.PUT | 0.60 | 0.0128* | 0.60 | 0.0136* |
| Rt.lOFC–Rt.PAL | 0.19 | 0.1165 | 0.19 | 0.1148 |
| Lt.vmPFC–Rt.PAL | 0.52 | 0.0045* | 0.52 | 0.0048* |
| Lt.vmPFC–Lt.PUT | 0.57 | 0.0258* | 0.56 | 0.0274* |
| Lt.vmPFC–Rt.CAU | 0.58 | 0.0250* | 0.59 | 0.0253* |
| Rt.vmPFC–Lt.PUT | 0.63 | 0.0053* | 0.63 | 0.0059* |
| **iTBS versus sham** | | | | |
| Rt.mOFC SUVR | 0.28 | 0.0271* | 0.28 | 0.0286* |
| Rt.SGC SUVR | -0.19 | 0.0504 | -0.20 | 0.0432* |
| Rt.lOFC–Lt.HPC | -0.12 | 0.3068 | -0.12 | 0.2942 |
| Lt.dmPFC–Rt.PUT | 0.73 | 0.0055* | 0.73 | 0.0058* |
| Rt.SFG–Rt.AMY | -0.32 | 0.2915 | -0.34 | 0.2658 |
| Rt.MFG–Rt.AMY | -0.32 | 0.3449 | -0.33 | 0.3255 |
